# Outdoor light at night (OLAN) is associated with chronotype but not with subjective sleep quality and sleep duration: a cross-sectional study in Japan

**DOI:** 10.64898/2026.12.11.773179

**Authors:** Taisuke Eto, Jun’ya Takakura, Kenichi Kuriyama, Takuya Yoshiike, Tomohiro Utsumi, Kentaro Nagao, Aoi Kawamura, Shingo Kitamura

## Abstract

**Objectives:** Outdoor light at night (OLAN) has been associated with adverse health problems. However, evidence remains limited, as most prior studies have focused either on chronotype or on sleep variables. This study investigated associations between OLAN and chronotype- and sleep-related indices in a nationwide Japanese sample.

**Methods:** We analyzed cross-sectional data from 2,114 adults aged 20–79 years, recruited via an internet-based survey reflecting the Japanese population distribution in 2017. The Morningness-Eveningness Questionnaire (MEQ) and the Munich ChronoType Questionnaire (MCTQ) were used to assess chronotype (MEQ score and sleep-corrected mid-sleep on free days: MSFsc) and social jetlag (SJL). Sleep quality and duration were measured by the Pittsburgh Sleep Quality Index (PSQI). OLAN exposure was quantified from nighttime radiance satellite data, aggregated by residential administrative divisions and categorized into quartiles. Multiple and logistic regression analyses were performed with hierarchical adjustments for demographic, economic, geographic, and lifestyle covariates.

**Results:** Higher OLAN levels were significantly associated with later MSFsc across all models (highest vs. lowest quartile: *β* = 0.23–0.30, *ps* < 0.05). MEQ scores were lower in high OLAN areas in crude and demographic-adjusted models, but not after full adjustment. OLAN was associated with ≥ 1 h SJL in the crude and demographic-adjusted models. No significant associations were observed between OLAN and sleep quality or duration.

**Conclusions:** In a large Japanese population, OLAN was associated with delayed chronotype but not with subjective sleep quality or duration. These findings highlight the possible relevance of OLAN as an environmental factor of circadian timing.

**What was known:** Outdoor light at night (OLAN) is increasingly recognized as an environmental factor that may affect circadian rhythms and sleep. Previous population-based studies have examined associations between OLAN and either chronotype or sleep-related outcomes, but evidence comparing these outcomes within the same nationwide population remains limited. In addition, these associations have not been investigated in a Japanese population.

**What this study adds:** Using data from 2,114 Japanese adults and satellite-derived estimates of area-level OLAN, we found that higher OLAN levels were significantly associated with a later chronotype (MSFsc), but not with subjective sleep quality or sleep duration. This study is the first to examine OLAN in relation to both chronotype and subjective sleep outcomes in Japan, and adds new knowledge that OLAN is associated with chronotype rather than sleep outcomes at least in the Japanese population.

## Introduction

Most living organisms, including humans, possess circadian rhythms of approximately 24 hours, regulated by biological clocks. There are individual differences in these circadian rhythms, which manifest as behavioral phenotypes such as sleep-wake cycles and daily activity patterns. This phenotypic individual difference is known as chronotype, an indicator reflecting the characteristics of an individual’s biological clock^1^. While approximately 50% of chronotype is genetically determined^2^ and correlates with circadian rhythm phase^3,4^, it is also known to be strongly influenced by environmental factors, particularly the light environment.

One of the primary environmental factors in modern society is Light at Night (LAN). Although artificial electric lighting at night makes people’s lives safer and enables 24-h activity, circadian rhythm and sleep timing are delayed by light exposure during the early biological night^5,6^. Consequently, chronic exposure to LAN induces evening chronotypes. Indeed, some field surveys have shown that LAN is associated with later circadian and/or sleep timing in rural areas^7–9^ and urban areas^10,11^. Findings have also been reported that camping life with limited access to artificial lighting^12,13^ advances circadian rhythm phases.

Evening chronotype has been reported as a risk factor for various health problems, such as cardiometabolic disorders^14,15^, mortality^16^ and depression^17^, as well as shorter sleep duration^18,19^ and poorer sleep quality^20^. Furthermore, the circadian phases in evening chronotypes are more likely to cause discrepancies with social time pressure (schedules enforced by schooling or employment). This discrepancy can lead to social jetlag: SJL^21^. SJL has been reported to be associated with obesity^22^, cardiovascular and metabolic diseases^23^, and depressive symptoms^24^. Therefore, investigating the effects of nighttime light on chronotype and other sleep and circadian rhythm characteristics is important for understanding how environmental factors interact with health and disease.

Among LAN, Outdoor Light at Night (OLAN) has recently garnered attention, particularly due to its wide-ranging impact and involuntary nature of exposure. OLAN, a form of “light pollution”^25^, is recognized as a rapidly increasing global issue, with an estimated 80% of the world’s population living under its influence^26^. Previous research has shown that exposure to OLAN is associated with chronotype^27^, sleep characteristics^28–31^, type 2 diabetes^32^ and mental conditions^33^. In particular, studies using satellite data have reported that people living in areas with high OLAN tend to be more evening chronotypes and have delayed sleep schedules than those living in darker areas^27,33,34^.

While evidence is gradually accumulating on the relationship between OLAN and chronotype and sleep, the association between chronotype and OLAN has been reported only in the German adolescent population^27^, limiting findings on age ranges. In addition, previous studies have examined either sleep variables or chronotype, and there are no studies that have examined both simultaneously in the same population to our knowledge. In considering the impact of OLAN on health issues, observations on both chronotype and sleep would provide important perspectives. Furthermore, no studies in Japan have examined the effects of OLAN on chronotype and sleep using satellite data.

Based on this background, we hypothesized that higher levels of OLAN exposure would be associated with (a) a shift toward an evening chronotype, (b) shorter sleep duration, and (c) increased SJL. Our study aimed to fill these gaps by investigating the association between OLAN and both chronotype and sleep variables in the Japanese population, mirroring the distribution of region, sex, and age, ranging from 20 to 79 years, within the national population of Japan.

## Methods

### Study Population

The target Japanese population for this study was respondents to an Internet survey conducted on the Nippon Research Center web panel in 2017. The survey aimed to collect 2,000 responses using quota sampling, with the populations of age (from 20 to 79 years), sex, and residential region reflecting those reported in the *Japan Statistical Yearbook 2017*^35^. To avoid abnormal sleep habits data skewing the results, the following exclusion criteria were applied: respondents whose 1) bedtime and sleep onset time were outside the range of 18:00 to 9:00, 2) wake time and rise time were outside the range of 0:00 to 15:00, and 3) sleep duration was not between 4 and 12 hours; and 4) those that were currently engaged in night shift work.

This study was approved by the Ethics Committee of the National Center of Neurology and Psychiatry (Approval No. A2023-012). A document describing the conduct of the study was provided on the Nippon Research Center’s web panel response site. This was a simplified online consent acquisition process, ensuring that all participants were guaranteed the opportunity to decline participation.

Participants were asked to respond to some questions on an online website for demographic information, such as sex, age, height, weight, zip/postal code in the region of residence, educational background, and period of current residence. In addition to these questions, participants responded to the following questionnaires related to chronotype and sleep conditions.

### Morningness-Eveningness Questionnaire: MEQ

The Japanese version of the Morningness-Eveningness Questionnaire: MEQ^36,37^ comprises 19 questions, where higher ME scores signify morning chronotype, and lower scores indicate evening chronotype^36^. The ME score ranges 16–86 and the scores are categorized into three types: evening (16–41 points), neither (42–58 points), and morning (59–86 points), following standard criteria^36^.

### Munich ChronoType Questionnaire: MCTQ

Munich ChronoType Questionnaire: MCTQ^4,38^ was used to obtain mid-sleep corrected for sleep debt on free days (MSFsc)^39^ and social jetlag (SJL)^21^. The MSFsc was computed from mid-sleep on free days (MSF) as a marker for chronotype (MSFsc = MSF – (Sleep duration on free days – average weekly sleep duration)/2)^18^. In the case that there is no difference between free days and work days, e.g., no regular work or holiday, participants were asked about their sleep behavior on “habitual days,” and a mid-sleep on a habitual day was defined as MSFsc. SJL is defined as the absolute difference between MSF and mid-sleep on work days (MSW), referring to the mismatches between an individual’s biological clock and their social schedules. In addition to the question on sleep behavior, participants were asked about taking the habit of cigarettes, alcohol, caffeine, and sleep medicine in MCTQ.

### Pittsburgh Sleep Quality Index: PSQI

Participants were asked to respond to a Japanese version of the Pittsburgh Sleep Quality Index (PSQI) questionnaire^40,41^ to obtain PSQI global score and sleep duration. The PSQI is a questionnaire to assess subjective sleep quality during the previous month. The PSQI global score means subjective sleep quality, ranging from 0 to 21, and higher global scores indicate lower subjective sleep quality.

### Outdoor Light at Night: OLAN

The data of outdoor light at night (OLAN) were observed using the Google Earth Engine (GEE) application. GEE is a cloud-based platform that makes it easy to access high-performance computing resources for processing very large geospatial datasets^42^. The datasets contain data of nighttime monthly average radiance (nW/cm^2^/sr) provided by the Visible Infrared Imaging Radiometer Suite (VIIRS) Day/Night Band (DNB), produced by the Earth Observation Group, Payne Institute for Public Policy^43^ and accessed via the Google Earth Engine platform. The data of nighttime monthly average radiance, i.e., OLAN, were obtained with about 500 meters resolution and were filtered to exclude data impacted by stray light, lightning, lunar illumination, and cloud cover prior to averaging. Figure 1 plots radiance data extracted using GEE on a map of Japan.

**Figure 1.**
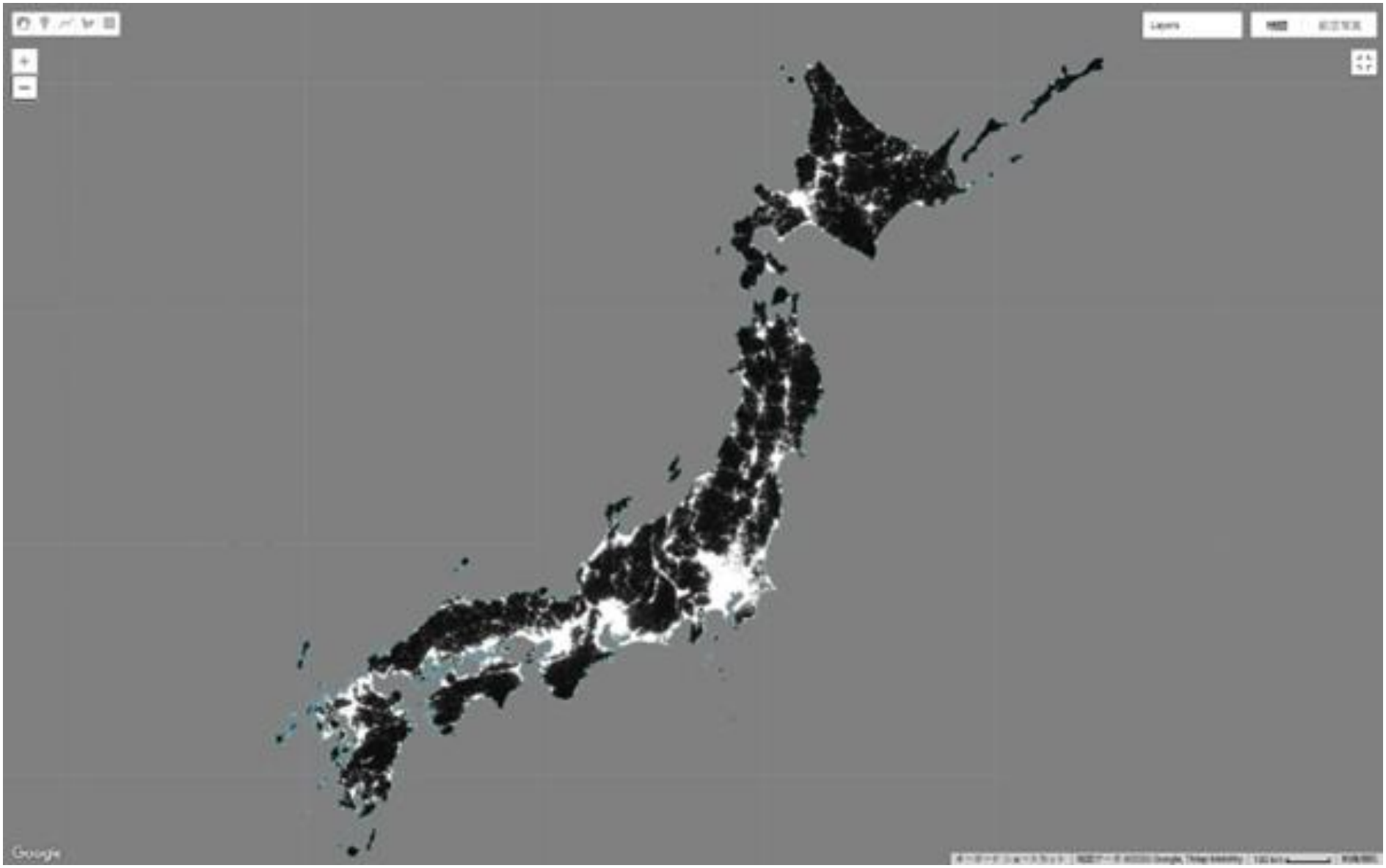
Distribution of calibrated outdoor light radiance at night in Japan. Base map: Google maps, data source: VIIRS via Google Earth Engine. Map data © Google. Nighttime light data were obtained from the VIIRS Day/Night Band and processed using Google Earth Engine. VIIRS data credit: Earth Observation Group, Payne Institute for Public Policy^43^.

The OLAN data were extracted using a JavaScript-based code editor provided by GEE. The data were aggregated and averaged from July 2016 to June 2017 at the level of administrative divisions in Japan, referred to as ‘cities, wards, towns and villages’. These divisions represent the fundamental local government units in Japan, each with its own administrative powers and responsibilities. The names of the administrative municipalities where the Internet survey respondents live were determined using their zip/postal codes using the data list published by Japan Post Co., Ltd^44^. Here, longitude and latitude were also obtained from the data list in the Ministry of Land, Infrastructure, Transport and Tourism, Japan^45^. The OLAN data and respondents’ data were mapped using the names of administrative divisions as a key. The assigned OLAN value represents the estimate for each respondent’s administrative division and should be interpreted as an area-level proxy, not as an individual-level measure of OLAN exposure. The OLAN level was divided into the lowest, 2^nd^, 3^rd^, and highest quartiles and treated as a categorical variable named OLAN level.

### Statistical analysis

The associations between chronotype-related (ME score and MSFsc) or sleep-related (PSQI total score and sleep duration) indices and OLAN level (lowest: reference, 2^nd^, 3^rd^, and highest) were examined using multiple regression analysis. Three models were constructed: Model 1 was an unadjusted (crude) model; Model 2 included covariates of sex, age, and BMI; and Model 3 further adjusted for additional factors, including municipality-level yearly taxable income per person, population, latitude, and longitude of the residential area, length of residence, educational background, and the presence or absence of alcohol, smoking, caffeine, or sleep medication use. Municipality-level taxable income per taxpayer was calculated from the “Survey on Municipal Taxation Status (FY2017)” published by the Ministry of Internal Affairs and Communications^46^. Because individual-level income data were not available, municipality-level taxable income was assigned to each participant as a proxy measure of individual socioeconomic status. Income values were matched to each respondent according to their municipality of residence derived from postal codes. Population data were obtained from the 2015 census. This was the most recent and comprehensive national population survey data available in Japan at the time of this survey. Logistic regression analyses were conducted using the same set of covariates to assess the relationship between OLAN levels and social jetlag (SJL). A cut-off of 1 hour was used to define SJL based on a previous study^47^, with the SJL < 1-hour group serving as the reference category. All statistical analyses were conducted in R 4.2.2 (R Core Team). To assess multicollinearity in multiple regression models, variance inflation factors (VIFs) were computed using the *car* v. 3.1.3 package^48^. A *p* <0.05 was considered statistically significant in all statistical analyses.

## Results

Responses in the web-based survey were obtained from 2,358 individuals. First, 12 respondents were excluded because their residential addresses could not be identified from postal codes during geocoding. Next, 13 respondents were excluded due to incomplete answers that prevented calculation of key variables, e.g., ME score. Among the remaining participants, 219 respondents met the predefined exclusion criteria and were further excluded. Consequently, 2,114 individuals were included in the final analysis (mean age 51.1 ± 15.4 years, ranging 20–79 years; 50.5% female) (Table 1).

**Table 1.** Characteristics of Respondent demographic data.

| Characteristic | N = 2114 |
|---|---|
| **Sex, n** |  |
| Male | 1047 |
| Female | 1067 |
| **Age, Mean±SD** | 51.1±15.4 |
| **Age group, n** |  |
| 20–29 | 245 |
| 30–39 | 328 |
| 40–49 | 409 |
| 50–59 | 379 |
| 60–69 | 436 |
| 70–79 | 317 |
| **BMI, Mean±SD** | 22.1±3.5 |
| **Residence area, n** |  |
| Hokkaido/Tohoku | 257 |
| Tokai/Koshinetsu/Hokuriku | 407 |
| Kanto | 677 |
| Kansai | 358 |
| Chugoku/Shikoku/Kyushu | 415 |
| **Income of residence local area (thousand yen), Mean±SD** | 3,414±782 |
| **Income of residence local area (thousand yen), n** |  |
| ≦2,499 | 493 |
| 2,500–3,999 | 1,336 |
| 4,000–5,999 | 256 |
| ≧6,000 | 29 |
| **Population of residence local area, Mean±SD** | 229,789±171,761 |
| **Population of residence local area (people), n** |  |
| ≦99,999 | 559 |
| 100,000–249,999 | 793 |
| 250,000–499,999 | 583 |
| ≧500,000 | 179 |
| **Latitude, Mean±SD** | 35.8±2.5 |
| **Longitude, Mean±SD** | 137.0±3.3 |
| **Education (years), Mean±SD** | 14.2±2.18 |
| **Education (years), n** |  |
| ≦12 | 770 |
| 13–16 | 1,238 |
| >16 | 106 |
| **Period of residence, n** |  |
| Less than 1 year | 84 |
| From 1 to less than 3 years | 155 |
| From 3 to less than 5 years | 143 |
| More than 5 years | 1,732 |
| **Smoking, n** |  |
| Yes | 354 |
| No | 1760 |
| **Alcohol, n** |  |
| Yes | 1,284 |
| No | 830 |
| **Caffeine, n** |  |
| Yes | 1922 |
| No | 192 |
| **Sleep medication, n** |  |
| Yes | 146 |
| No | 1,968 |

Table 2 shows results for OLAN level, chronotype-related and sleep-related outcomes. The mean light intensity of the lowest, 2^nd^, 3^rd^ and highest OLAN levels were 1.23 ± 0.61, 4.71 ± 1.16, 13.2 ± 3.98 and 34.5 ± 11.3 nW/cm^2^/sr, respectively (Fig. 2). The mean ME score and MSFsc were 54.4 ± 7.4 and 3.44 ± 1.38 h, respectively. The mean SJL was 0.45 ± 0.65 h, and the number of people who experienced SJL of 1 hour or more was 395, indicating 18.7 % of 2,114 individuals. The mean PSQI global score and subjective sleep duration were 4.25 ± 2.44 and 6.7 ± 1.0 hours, respectively.

**Table 2.** Characteristics of OLAN: outdoor light at night, MEQ: morningness-eveningness questionnaire, MCTQ: Munich chronotype questionnaire and PSQI: Pittsburgh sleep quality index.

| Characteristic |  |
|---|---|
| **OLAN level (nW/cm<sup>2</sup>/sr), Mean±SD** |  |
| Lowest | 1.23±0.61 |
| 2<sup>nd</sup> | 4.71±1.16 |
| 3<sup>rd</sup> | 13.2±3.98 |
| Highest | 34.5±11.3 |
| **MEQ, Mean±SD** | 54.4±7.4 |
| **MSFsc (hours), Mean±SD** | 3.44±1.38 |
| **Social jetlag (hours), Mean±SD** | 0.45±0.65 |
| **Social jetlag ≥ 1h, n** |  |
| Yes | 395 |
| No | 1719 |
| **PSQI global score, Mean±SD** | 4.25±2.44 |
| **Sleep duration (hours), Mean±SD** | 6.70±1.03 |

**Figure 2.**
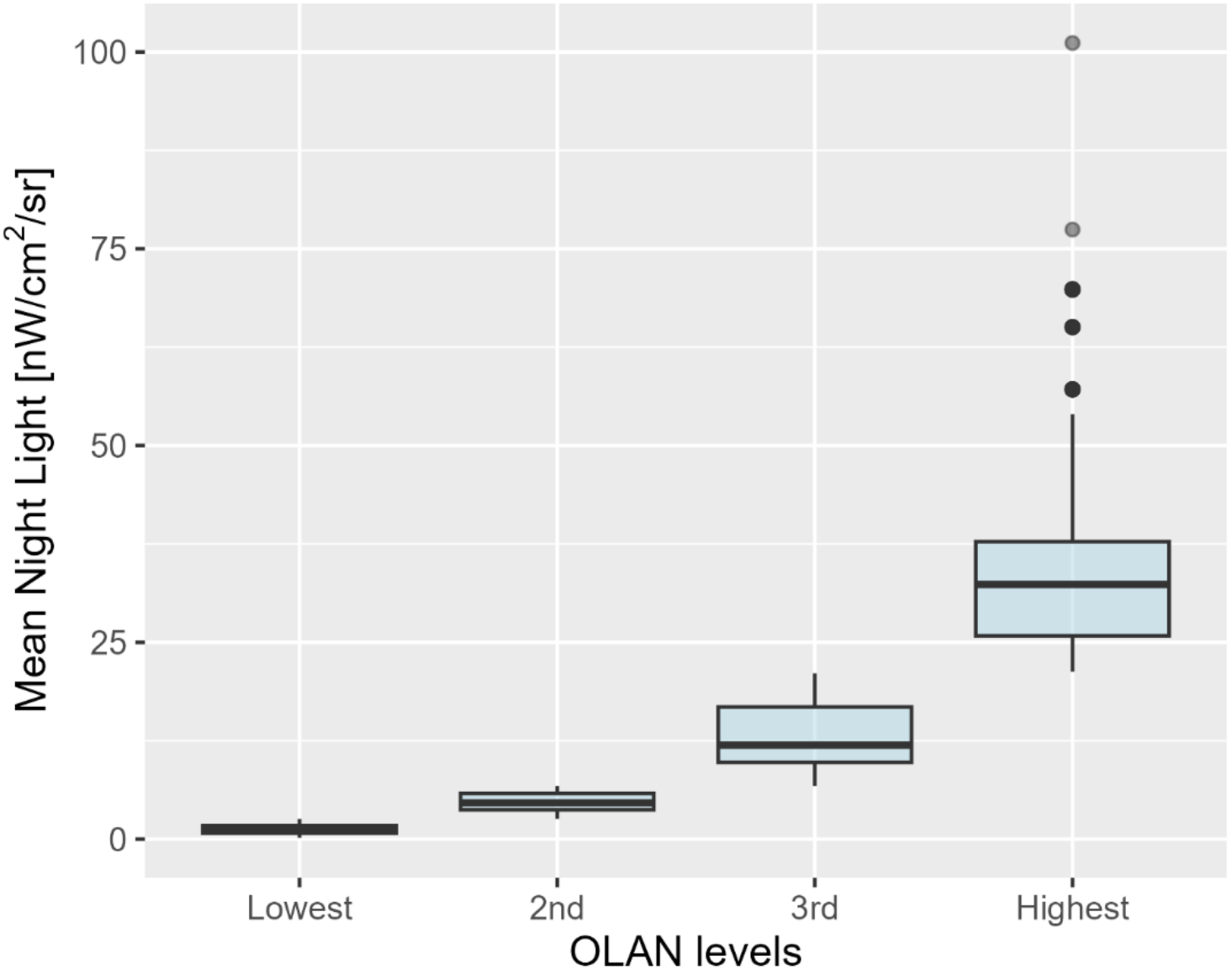
Box plot for distribution of OLAN levels.

Table 3 shows the results of multiple regression analysis for examining the associations between chronotype-related indices (A: ME score and B: MSFsc) and OLAN levels. Multiple regression analysis on ME score yielded that all models (Model 1, 2 and 3) are statistically significant models (*ps* < 0.05), indicating that the regression model as a whole provided a meaningful fit to ME score. The highest VIF was 1.11 in Model 2 and 2.69 in Model 3, suggesting that multicollinearity was not a concern. Model 1 (crude model) and Model 2 (adjusted with age, sex and BMI) indicated that the ME scores of people who lived in the area with the highest OLAN levels were significantly lower than those with the lowest OLAN levels (Model 1: −1.03 [95% Confidence Interval (CI): −1.93, −0.13] and Model 2: −0.94 [95%CI: −1.78, −0.11]). Meanwhile, Model 3, which is an adjusted model with covariates of Model 2 plus yearly income per person, population, latitude, and longitude of the residential area, length of residence, educational background, and the presence or absence of alcohol, caffeine, or sleep medication use, indicated that there are no significant association between OLAN levels and ME score (highest OLAN level: −0.57 [95%CI: −1.60, 0.47]). Regarding MSFsc, all models provided statistically significant meaningful fits to MSFsc (*ps* <0.0001). Models 1 and 2 showed that the MSFsc of people who lived in the area with the highest OLAN levels were significantly later than those with the lowest OLAN levels (Model 1: 0.30 hours [95%CI: 0.13, 0.46] and Model 2: 0.29 hours [95%CI: 0.13, 0.45]). Unlike the results for the ME score, a result for Model 3 adjusted with potential confounders showed that MSFsc of the people who lived in the area with higher OLAN levels were significantly later (highest OLAN level: 0.23 hours [95%CI: 0.04, 0.43]), as well as Models 1 and 2.

**Table 3.** Multiple regression analysis for examining the associations between chronotype-related indices and OLAN levels, (A) ME score and (B) MSFsc. OLAN: outdoor light at night, ME score: morningness-eveningness score and MSFsc: mid-sleep on free days corrected for sleep debt.

| (A) ME score |  |  |  |
|  | Model 1 | Model 2 | Model 3 |
| OLAN level | Estimate score<br>(95% CI) | Estimate score<br>(95% CI) | Estimate score<br>(95% CI) |
|---|---|---|---|
| Lowest | Ref. | Ref. | Ref. |
| 2<sup>nd</sup> | −0.10<br>(−1.00, 0.79) | 0.11<br>(−0.72, 0.95) | 0.24<br>(−0.62, 1.11) |
| 3<sup>rd</sup> | 0.38<br>(−0.52, 1.28) | 0.20<br>(−0.64, 1.04) | 0.38<br>(−0.53, 1.28) |
| Highest | −1.03 *<br>(−1.93, −0.13) | −0.94 *<br>(−1.78, −0.11) | −0.57<br>(−1.60, 0.47) |
| (B) MSFsc |  |  |  |
|  | Model 1 | Model 2 | Model 3 |
| OLAN level | Estimate in hours<br>(95% CI) | Estimate in hours<br>(95% CI) | Estimate in hours<br>(95% CI) |
| Lowest | Ref. | Ref. | Ref. |
| 2<sup>nd</sup> | −0.03<br>(−0.20, 0.13) | −0.06<br>(−0.22, 0.09) | −0.09<br>(−0.25, 0.08) |
| 3<sup>rd</sup> | −0.02<br>(−0.19, 0.14) | 0.01<br>(−0.15, 0.17) | −0.02<br>(−0.20, 0.15) |
| Highest | 0.30 ***<br>(0.13, 0.46) | 0.29 ***<br>(0.13, 0.45) | 0.23 **<br>(0.04, 0.43) |

Model 1 was a crude model.
Model 2 was adjusted for age, sex and BMI.
Model 3 included covariates from Model 2 plus the yearly income per person, population of the residential local area, latitude, longitude, education, period of residence, smoking, alcohol, caffeine and sleep medication.
Significant levels: \**P* < 0.05, \*\**P* < 0.01, \*\*\**P* < 0.001.

Table 4 shows the results of logistic regression analysis for examining the association between OLAN and the experience of SJL. The results of Model 1 and Model 2 showed that the highest OLAN level was significantly associated with SJL of 1 hour or more compared with the lowest OLAN level (Model 1: Odds Ratio(OR) = 1.43 [95% CI: 1.06, 1.95] and Model 2: OR = 1.45 [95% CI: 1.06, 1.99]). However, Model 3 adjusted with potential confounders indicated that there was no statistically significant association between the experience of SJL of more than 1 hour and OLAN levels.

**Table 4.** Logistic multiple regression analysis for examining the contribution of OLAN to the experience of SJL of 1 hour or more. OLAN: outdoor light at night and SJL: social jetlag.

|  | Model 1 | Model 2 | Model 3 |
| OLAN level | Odds ratio<br>(95% CI) | Odds ratio<br>(95% CI) | Odds ratio<br>(95% CI) |
|---|---|---|---|
| Lowest | Ref. | Ref. | Ref. |
| 2<sup>nd</sup> | 1.01<br>(0.74, 1.39) | 0.97<br>(0.70, 1.36) | 1.02<br>(0.72, 1.44) |
| 3<sup>rd</sup> | 1.05<br>(0.76, 1.45) | 1.08<br>(0.78, 1.50) | 1.09<br>(0.76, 1.55) |
| Highest | 1.43 *<br>(1.06, 1.95) | 1.45 *<br>(1.06, 1.99) | 1.36<br>(0.92, 2.03) |

Model 1 was a crude model.
Model 2 was adjusted for age, sex and BMI.
Model 3 included covariates from Model 2 plus the yearly income per person, population of the residential local area, latitude, longitude, education, period of residence, smoking, alcohol, caffeine and sleep medication.
Significant levels: <sup>\*</sup>*P* < 0.05.

Table 5 shows the results of multiple regression analysis for examining the associations between sleep indices (A: PSQI global score and B: sleep duration) and OLAN levels. Model 1 and Model 2 did not show statistically significant model fit (*p* > 0.05), while Model 3 demonstrated a significant overall fit. However, across all models, the OLAN levels were not significantly associated with the PSQI score. A similar pattern was observed for sleep duration extracted from PSQI. Neither Model 1 nor Model 2 showed a statistically significant overall fit, whereas Model 3, which adjusted for a wider range of potential confounders, demonstrated a significant fit. Nevertheless, no significant associations between OLAN levels and sleep duration were confirmed in any of the models.

**Table 5.** Multiple regression analysis for examining the associations between subjective sleep-related indices and OLAN levels, (A) PSQI global score and (B) sleep duration. OLAN: outdoor light at night and PSQI: Pittsburgh sleep quality index.

| (A) PSQI global score |  |  |  |
|  | Model 1 | Model 2 | Model 3 |
| OLAN level | Estimate score<br>(95% CI) | Estimate score<br>(95% CI) | Estimate score<br>(95% CI) |
|---|---|---|---|
| Lowest | Ref. | Ref. | Ref. |
| 2<sup>nd</sup> | −0.09<br>(−0.38, 0.21) | −0.12<br>(−0.42, 0.17) | −0.23<br>(−0.50, 0.05) |
| 3<sup>rd</sup> | −0.05<br>(−0.35, 0.25) | −0.04<br>(−0.34, 0.25) | −0.08<br>(−0.37, 0.21) |
| Highest | −0.20<br>(−0.49, 0.1) | −0.22<br>(−0.51, 0.08) | −0.25<br>(−0.58, 0.08) |
| (B) Sleep duration |  |  |  |
|  | Model 1 | Model 2 | Model 3 |
| OLAN level | Estimate in hours<br>(95% CI) | Estimate in hours<br>(95% CI) | Estimate in hours<br>(95% CI) |
| Lowest | Ref. | Ref. | Ref. |
| 2<sup>nd</sup> | 0.04<br>(−0.09, 0.16) | 0.04<br>(−0.09, 0.16) | 0.03<br>(−0.10, 0.16) |
| 3<sup>rd</sup> | 0.02<br>(−0.11, 0.14) | 0.01<br>(−0.11, 0.14) | 0.01<br>(−0.12, 0.15) |
| Highest | −0.09<br>(−0.22, 0.04) | −0.09<br>(−0.22, 0.03) | −0.09<br>(−0.24, 0.07) |

Model 1 was a crude model.
Model 2 was adjusted for age, sex and BMI.
Model 3 included covariates from Model 2 plus the yearly income per person, population of the residential local area, latitude, longitude, education, period of residence, smoking, alcohol, caffeine and sleep medication.

## Discussion

In this study, we examined the associations between OLAN levels and chronotype-related (ME score, MSFsc and SJL) and sleep-related (PSQI global score and sleep duration) indices in about 2,000 Japanese population, reflecting the ratio of sex, age and resident area’s population in Japan in 2017, using GEE application.

The multiple regression analysis for examining the relationship between chronotype-related indices and OLAN levels showed that OLAN was significantly associated with MSFsc and partially associated with ME score. These findings partially support a previous study showing that German adolescents living in brightly illuminated urban districts had an evening-type orientation(Vollmer et al., 2012), and further highlight that higher residential OLAN is also associated with evening chronotype tendencies in the Japanese population. Notably, our sample was designed to reflect the national distribution of region, sex, and age, ranging from 20 to 79 years. Although we cannot establish causal relationships between OLAN and chronotype, OLAN might be a possible factor associated with later chronotype because nighttime light exposure delays the human circadian rhythm phase^5,6^. A high value of OLAN would mean that not only are there many opportunities to go outside and be exposed to light at night, but also there are possibilities of OLAN shining into the bedroom.

While significant associations between MSFsc and OLAN were observed in all models, the statistically significant contribution of OLAN to ME score was not confirmed when the model was adjusted for potential confounders, i.e., using Model 3. Although MEQ is significantly correlated with circadian rhythm phase^49^, it includes multiple factors, and there are components other than circadian rhythm phase^50^. Therefore, when only the circadian rhythm factors of MEQ are extracted, the correlation with circadian rhythm phase improves compared to the overall MEQ score^51^. On the other hand, MCTQ uses MSFsc as an indicator reflecting the synchronized phase, resulting in a stronger correlation than MEQ^4^. Similarly, Burgess et al. demonstrated that the phase advance in dim light melatonin onset (DLMO), which is the gold standard of the internal circadian phase, after morning light treatment intervention was more strongly explained by MSFsc than ME score^52^. They stated that the result may be reflected in the fact that the MEQ assesses a broader range of activities beyond sleep and circadian behavior, including preferred clock times in various hypothetical activities (e.g., physical exercise, test and work)^36,52^. In this study, therefore, the differences in the results for MSFsc and ME score may demonstrate that the effects of light exposure on internal circadian phase delay were highlighted in the MSFsc, and the effects of social confounders were highlighted in the ME score.

SJL of 1 hour or more was significantly associated with OLAN in a residential area in both the crude model (Model 1) and the model adjusted for individual characteristics (Model 2). However, the association was attenuated and no longer statistically significant after further adjusting for sociodemographic and lifestyle variables (Model 3). This result contrasts with the results for MSFsc, which remained significantly associated with OLAN across all models. Because it has been reported that an eveningness chronotype is a risk factor for SJL^21^, a significant association between OLAN and SJL might have been expected. However, the association did not persist after full adjustment. This result suggests that SJL might be predominantly associated with social constraints -such as work schedules linked to income and education, and lifestyle habits associated with urbanization- rather than by environmental light exposure itself. In other words, while OLAN may influence the biological clock (MSFsc), its translation into SJL appears to be overridden by the rigid temporal structures of modern society (e.g., work schedules), which are captured by the covariates in our fully adjusted model. Similarly, the significant association between OLAN and ME scores has not been observed after adjustment for social factors. Together, these findings indicate that although OLAN is independently related to internal circadian timing, its translation into SJL or ME score depends primarily on social context.

In contrast to the results of chronotype-related indices, there were no significant associations between sleep-related indices, i.e., PSQI global score and sleep duration, and OLAN. These findings are inconsistent with some previous studies, which have reported that the higher OLAN was significantly associated with shorter sleep duration^28–30,34,53^. This discrepancy may be caused by the differences in characteristics of the target populations from previous studies. Our participants included Japanese young adults in their 20s to older adults in their 70s, while the target populations in the previous studies were middle-aged to older adults^28–30^ or children to adolescents^53^. Although Ohayon and Milesi’s study in the US targeted respondents who were more than 18 years old, similar to our study, Johnson et al. have reported that there are racial/ethnic differences in the contributions of the OLAN to sleep duration, and the significant effects of OLAN on sleep duration were not observed in Asian people, despite confirming the significant effects in other racial/ethnic groups (Black, Mexican and White)^54^. Therefore, the discrepancy in the results between the previous and our studies may be due to differences in cultural lifestyle. Additionally, the fact that our targeted Japanese population had relatively shorter sleep duration may also have been a factor in why the results did not support the previous study. The mean sleep duration was 6.7 hours, and approximately 60% of the respondents slept less than six hours. There might be no significant association between sleep-related indices and OLAN because the effect sizes of social factors that cause short sleep duration and chronic sleep debt in the Japanese people would be stronger than the environmental factors such as OLAN.

Although our results revealed the possibility that OLAN is associated with chronotype and social jetlag, not subjective quality and quantity of sleep in the Japanese population, our study has some limitations. First, the chronotype- and sleep-related indices are based on self-reported questionnaires, not objective measures such as actigraphy. Actigraphy has been used to objectively monitor circadian and sleep parameters^55^. Using an objective measure such as actigraphy, it may be possible to investigate the association between OLAN and chronotype and/or sleep with non-biased data, including self-report bias, but this is an area for future study. Next, while approximately 20% of respondents had experienced SJL of 1 hour or more, a previous study surveying SJL in Japan reported that the percentage of participants with SJL of 1 hour or more was about 40%. Compared to the percentage of participants who experienced SJL of 1 hour or more studied in other countries^56–58^, the values in this study appear to be small. Although respondents’ characteristics reflected the distribution of age, sex, and resident area within the Japanese national population, we cannot exclude the possibility that there were some sampling biases in our population derived from the Internet Panel. Finally, environmental, social, and lifestyle factors other than OLAN, such as indoor artificial light at night, noise, temperature, working style and family composition, were not considered, and these factors would be potential confounding factors. Nevertheless, it is not easy to completely rule out confounding factors in the design of this study, and despite the possibility of the presence of confounding factors, this study, which highlights the association between OLAN and chronotype and sleep in a large nationwide sample of the Japanese population, could provide important insights in the field of public health in Japan.

## Conclusions

Our findings suggest that OLAN is associated with chronotype, especially MSFsc, but not with subjective quality and quantity of sleep in a large nationwide sample of the Japanese population. This indicates that not only indoor artificial light but also outdoor artificial light at night should be considered when examining health issues related to circadian rhythms and sleep. Future studies would need to measure environmental and sleep-wake rhythms at the individual level and further investigate the impact of environmental factors, including OLAN, on chronotype and sleep.

## Data sharing

The individual-level data underlying this article, including de-identified participant data, will not be shared publicly or with external researchers because participants were not asked to consent to such data sharing. No individual-level data will be made available upon request.

## Ethics approval

This study was approved by the Ethical Committee of the National Center of Neurology and Psychiatry (Approval No. A2023-012), Japan. The study was conducted in accordance with the Declaration of Helsinki.

## Informed consent

A document describing the conduct of the study was provided on the Nippon Research Center’s web panel response site. This was a simplified online consent acquisition process, ensuring that all participants were guaranteed the opportunity to decline participation.

## Author contributions

Conceptualization: TE, SK; Methodology: TE, JT, SK; Software: TE, SK; Validation: SK; Formal analysis: TE; Investigation: TE, SK; Resources: TE, KK, SK; Data curation: TE; Writing – Original draft: TE; Writing – Review & Editing: JT, KK, TY, TU, KN, AK, SK; Visualization: TE; Supervision: SK; Project administration: SK; Funding acquisition: TE, SK.

## Study registration

Japan Registry of Clinical Trials (jRCT), https://jrct.mhlw.go.jp/, jRCT1030230179.

## Declaration of generative AI and AI-assisted technologies in the manuscript preparation process

The authors declare that they used ChatGPT (multiple model versions, OpenAI) to assist with English language editing and refinement of this manuscript. The authors reviewed and edited the AI-assisted text as needed and take full responsibility for the content of the published article.

